# Histone gene copy number compensation

**DOI:** 10.64898/2026.12.18.775238

**Authors:** Vasudha Vandadi, Hina Sultana, Alexis K. Hirth, Whitney N. Saucier, Harmony R. Salzler, Gregory Matera

## Abstract

Replication-dependent (RD) histone genes are present in many copies, and their products must be supplied in balanced amounts during each S phase. Because multigene families expand and contract rapidly, maintaining output as copy number changes is a general problem. The *Drosophila* RD histone locus contains a single tandem array whose copy number can be manipulated genetically. We used PRO-seq to measure transcription after an eighteen-fold reduction in histone gene number. Animals carrying 12 rather than 216 copies produce ∼25% of wild-type nascent histone output, representing a 4.4-fold increase per copy. This increase is mainly due to greater release of paused polymerase into productive elongation, placing histone genes among the most active in the genome. Compensation is not uniform: H3 and H4 fall furthest below wild-type levels, whereas H2B and H1 run in relative surplus. Transcription of replication-independent (RI) histone genes, including *H3.3A/B* and *His4r*, does not rise to compensate. Yet loss of these RI genes becomes increasingly deleterious as RD copy number falls. Downstream of the 3′ processing site, polymerase accumulates at a conserved run of T residues, and polymerase beyond this site rises largely in proportion to transcription. Transcriptional compensation is therefore partial and stoichiometrically uneven.

## Introduction

Genes encoding the components of stable, stoichiometrically defined complexes must be transcribed in the correct relative amounts to support proper complex assembly. When the required amount of a given product is very large, this demand is often met by multigene families containing numerous copies of the same gene. Such copies may be dispersed, clustered at one or several loci, or arranged in tandem arrays. Whatever the arrangement, the output achieved through copy number expansion creates a potential vulnerability: if the amount scales directly with the number of copies, any change in that number will proportionally alter output of the gene product. This vulnerability is most acute for tandem arrays, which are prone to expansion and contraction through unequal exchange between repeats (Smith, 1976; Shukla et al., 2025). Copy number at such loci can therefore change rapidly over evolutionary time and vary between individuals of the same species. For example, the organization of the U2 small nuclear RNA genes (*RNU2* in human) is itself evolutionarily labile: these genes are dispersed in the mouse but organized into tandem arrays in primate genomes (Matera et al., 1990). Further, the human *RNU2* array is highly unstable, with array sizes differing substantially among individuals and populations, and a mitotic mutation rate exceeding that observed in meiosis (Liao et al., 1997; Schaap et al., 2013; Tessereau et al., 2014).

In practice, however, gene output does not always track with copy number. Studies of the human U1 and U2 snRNA gene arrays showed that altering gene dose does not produce a proportional change. That is, the average transcription per gene copy adjusts, such that total steady-state snRNA levels are largely preserved across a broad range of array sizes (Mangin et al., 1985; Bailey et al., 1995; Frey et al., 1999; Frey and Matera, 2001). A key feature of the experimental design in these studies was the introduction of functionally neutral point mutations into the ectopically expressed genes, allowing their transcripts to be distinguished from those of the endogenous loci. Using this approach, the addition of ectopic U1 genes was shown to reduce output from the endogenous U1 array while leaving the endogenous U2 genes unaffected (Mangin et al., 1985). When applied to the *Drosophila* replication-dependent (RD) histone genes, this same strategy showed that total histone transcript levels are maintained when transgenic copies are added to the endogenous locus (McKay et al., 2015). In animals bearing a homozygous transgenic array in the presence of the endogenous locus, output from the endogenous genes falls, such that the combined output from both arrays approximates that of wild-type animals. Compensation of this kind is therefore not restricted to a single gene or organism. In cases where it has been examined, compensation acts within family boundaries: per-copy transcription responds to the aggregate output of the same gene family, but not to that of a related one.

With respect to the metazoan RD histone genes, the challenge of maintaining balanced output from a tandem array of variable size is especially acute. During each S phase, the cell must produce a large but precisely regulated amount of histone protein to package its newly replicated genome. In *Drosophilids*, all five RD histone genes are encoded within a single 5-kb repeat unit that is tandemly reiterated to form the so-called histone complex, *HisC*. Estimates of the array size in *D. melanogaster* range from approximately 100 to 110 copies per haploid genome, depending on strain and method of measurement (Lifton et al., 1978; McKay et al., 2015; Bongartz and Schloissnig, 2019). This organization differs from that of human snRNA arrays in an important respect. Because the U1 and U2 genes occupy physically separate loci, a compensation mechanism acting locally on one array does not influence expression of the other. At *HisC*, by contrast, the five RD histone subtypes share a single repeat unit, so any mechanism operating on the array as a whole would be expected to act on all five subtypes in concert.

Animal genomes also encode replication-independent (RI) histone variants: genes located outside the tandem array whose products are structurally related to their replication-dependent cousins, but are expressed throughout the cell cycle as well as in post-mitotic cells. In *Drosophila*, these include the H3 variants, *His3.3A* and *His3.3B*, the H2A variant, *His2Av*, and the H4 replacement, *His4r*. Because the RD and RI histone genes encode closely related products from physically separate loci, this system permits a test of whether output compensation extends across gene family boundaries.

Here, we used PRO-seq, which maps engaged RNA polymerase with high resolution, to directly measure the transcriptional consequences of histone gene copy number loss. We found that animals with an eighteen-fold reduction in RD histone gene copy number produced roughly a quarter of wild-type nascent transcript output. This partial compensation increased per-copy polymerase density in both the promoter-proximal pause region and, to a larger extent, the gene body, consistent with enhanced release of paused polymerase into productive elongation. In the histone replacement background, this compensation pushed individual RD histone gene copies to rank among the most highly transcribed loci in the genome. However, compensation was incomplete and unevenly distributed across the five RD subtypes, distorting the stoichiometric balance among them. The RI histone variants did not respond to this imbalance in a subtype-specific manner, yet genetic loss of these variants showed that their relatively small transcriptional contribution was disproportionately required for viability when replication-dependent histone copy number is low. Together, these results demonstrate that the *Drosophila* histone locus compensates for copy number loss by increasing transcription per copy, but that this compensation is incomplete and stoichiometrically uneven. Moreover, the RI histone variants perform an essential function that scales with the severity of the underlying RD subtype deficit.

## Results

We used the *Drosophila* histone gene replacement system (McKay et al., 2015; Meers et al., 2018) to reduce histone gene copy number in an otherwise controlled genetic background. In this system, animals homozygous for a deletion of *HisC* are rescued by a hemizygous transgenic array bearing 12 copies of the histone repeat unit, integrated at a single ectopic site (*VK33*; Fig. 1A). Because the endogenous *HisC* locus contains 108 repeat units per haploid genome (McKay et al., 2015), histone replacement animals carry eighteen-fold fewer RD histone genes than do genotypes with an intact endogenous array (12 versus 216 per diploid genome; *yw* and *Set2Δ*; Figs. 1A, B).

**Figure 1.**
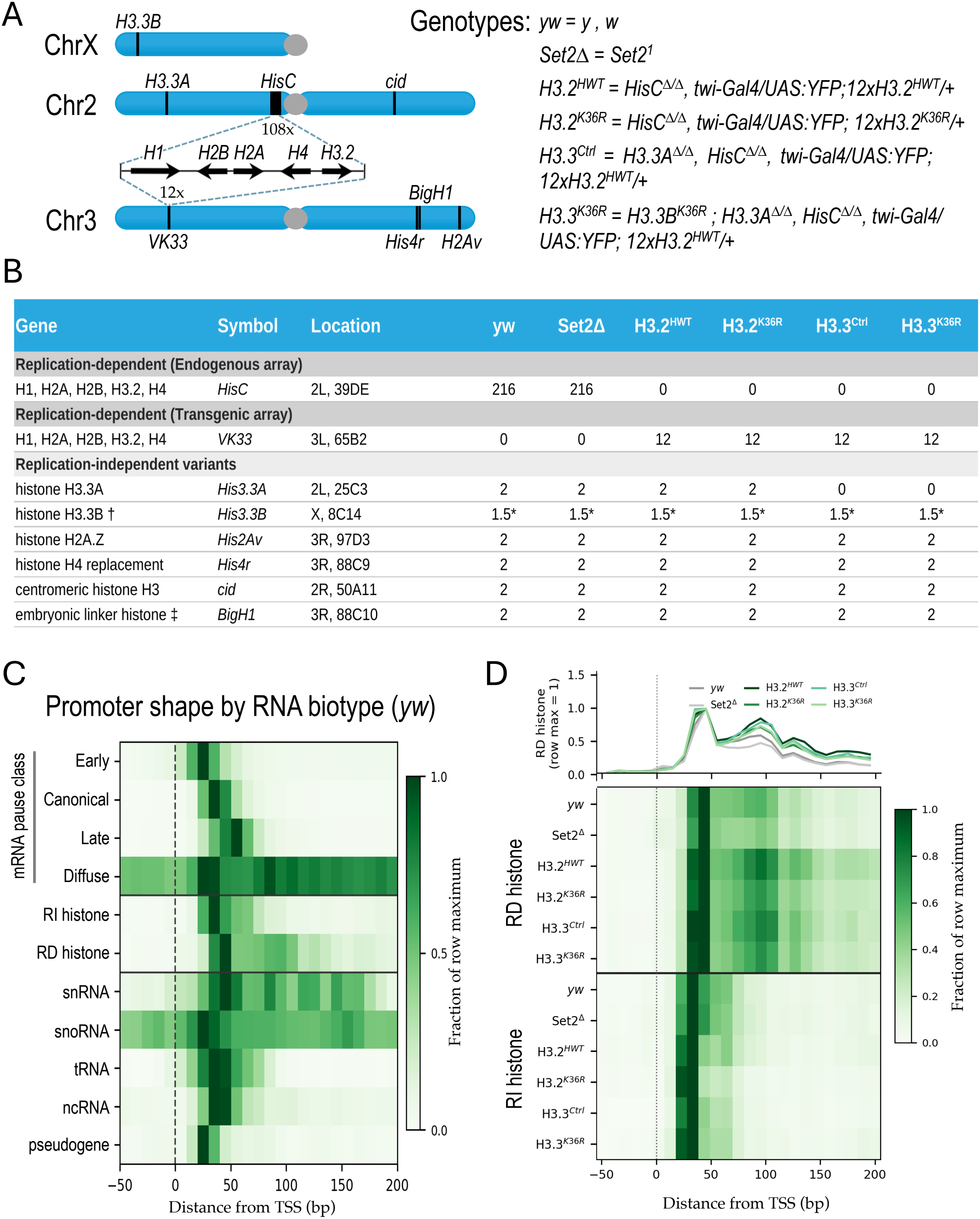
Promoter architecture of the replication-dependent histone genes. (A) Organization of the *Drosophila* histone repeat unit and the histone replacement system. Each 5-kb unit encodes all five RD histone genes; arrows indicate direction of transcription. In replacement animals, the endogenous *HisC* locus is deleted and a transgenic array of 12 units is integrated at VK33. (B) Genotypes used in this study, with the number of RD histone gene copies per diploid genome. (C) 3′ PRO-seq signal in *yw* wing discs around the TSS for eleven classes of RNA, including four classes of mRNA promoters grouped by pause-region shape (Early, Canonical, Late and Diffuse; see Methods), RD histone genes (n = 102, anchored on corrected TSSs) and RI histone variant genes. Each profile is scaled to its own maximum. (D) Promoter profiles at RD histone genes (top) and RI variant genes (bottom) in all six genotypes, scaled to the pause peak.

We used four such replacement genotypes, each carrying the same 12x array encoding either wild-type histone H3.2 (*H3.2^HWT^*), or an arginine substitution mutant at lysine-36 (*H3.2^K36R^*). Two of these genotypes additionally carried mutations at the replication-independent histone H3.3 genes: deletion of *His3.3A* alone (*H3.3^Ctrl^*), or deletion of *His3.3A* combined with a K36R substitution at the endogenous *His3.3B* locus (*H3.3^K36R^*; Fig. 1B).

Thus, the RI variant genes *His3.3B*, *His2Av*, and *His4r* were present at native copy number in every genotype examined.

As shown in Figure 1A, each 5-kb repeat unit encodes all five RD histone genes, arranged as two divergently transcribed gene pairs alongside a fifth gene that is transcribed independently. *His3* (*H3.2*) and *His4* (*H4*) lie head-to-head, with their transcription start sites (TSSs) separated by roughly 260 bp; *His2A* (*H2A*) and *His2B* (*H2B*) form a second divergent pair with a similar spacing of roughly 230 bp. *His1* (*H1*) lies between the two pairs, tandem to *H3.2* and convergent with *H2B*, with no divergent promoter partner of its own (Fig. 1A). This compact, bidirectional arrangement places every replication-dependent histone promoter within a few hundred base pairs of at least one other actively transcribed gene.

### Replication-dependent histone promoters are architecturally distinct

To determine whether RD histone promoters differ from those of other RNA biotypes in pause position and shape, we compared *yw* 3′ PRO-seq signal (the 3′ ends of nascent RNAs, which mark the positions of engaged polymerase) in promoter-proximal regions downstream of the dominant TSS for each gene, as established previously using 5′ PRO-seq in third instar wing imaginal discs (Sultana et al., 2026). Because both FlyBase annotations and dominant TSS calls misplace the start sites of certain RD histone genes, we anchored these genes instead on corrected TSSs derived from more direct mapping approaches (Nechaev et al., 2010; Guglielmi et al., 2013; see Methods). We analyzed these genes by pause region shape to generate eleven different classes of RNA (Fig. 1C). Four of these classes were generic Pol II mRNA promoters, grouped by pause region shape (Early, Canonical, Late, and Diffuse; see Methods). The per-gene profiles underlying each of these class averages are shown in Figure S1. Note that the RI histone genes were split out from the other classes for ease of comparison. Across these eleven promoter classes, polymerase occupancy peaked within a narrow window, 25 to 55 nt downstream of the TSS (Fig. 1C), indicating that the general timing of the earliest polymerase pause did not differ substantially by RNA class.

The profile downstream of this pause, however, differed between the RD histone and other mRNA promoters (Figs. 1C and S1). At annotated RD histone genes (n = 102), the pause peak was at +45 nt, between the Canonical (+35 nt) and Late (+55 nt) mRNA classes, and signal upstream of the TSS was low (2% of peak height), as for Canonical mRNA promoters and the four RI histone variant genes (*His3.3A*, *His3.3B*, *His2Av*, and *His4r*). Beyond +150 nt, RD histone genes retained 14% of peak signal, compared with 2–4% for all four mRNA classes and 9% for the RI variants. The small nuclear RNA (snRNA), small nucleolar RNA (snoRNA) and Diffuse mRNA classes carried more downstream signal still, so this feature distinguishes the RD histone genes from other mRNA promoters and from the RI variants, but not from every RNA class. The distinctive promoter architecture at *HisC* is therefore a property of the replication-dependent array itself, not a general feature of histone gene promoters.

### Pause position is unchanged by copy number and residue substitution

Having established that RD histone promoters differ architecturally from other RNA classes, we asked whether this architecture itself changed following histone gene copy number reduction or K36R substitution. We compared promoter shape at RD histone genes and at the four RI variant genes across all six genotypes (Fig. 1D). The position of the pause and the magnitude of upstream signal at RD histone genes were similar in *yw* and *Set2*Δ (216 copies) and in the four 12-copy replacement genotypes, correlating closely with the *yw* profile (r = 0.95–0.99 across the four 12-copy genotypes and *Set2*Δ; Fig. 1D, top). The one consistent difference lay downstream of the pause: post-pause signal roughly doubled in the 12-copy genotypes (0.23–0.31 of peak height, compared with 0.14 in *yw*), whereas *Set2*Δ resembled *yw*. The four RI variant genes retained a canonical mRNA-like promoter shape in every genotype tested (r = 0.88–1.00; Fig. 1D, bottom).

Copy number reduction therefore leaves the architecture of initiation at RD histone genes unchanged. Further, incorporation of K36R-substituted histones into chromatin did not measurably alter promoter architecture at the RD histone locus itself. Together, these results rule out a change in pause position as an explanation for how the RD array compensates for reduced copy number. These findings instead direct our attention to the magnitude of that compensation, which we address next.

### Reduced copy number is compensated by increased per-copy transcription

To determine how the replication-dependent array compensates for an eighteen-fold reduction in gene copy number, we measured total nascent transcription across the RD arrays as a fraction of the entire PRO-seq library. In *yw*, the RD histone genes accounted for 19.1% of all 3′ PRO-seq signal across the 10,242 loci in the reference set, compared with 4.4–5.8% in the four 12x histone replacement genotypes (Table T1B). After normalization (see Methods), array output in the 12x genotypes was 22–27% of that in *yw* (mean 24%, n = 12 libraries; p = 0.026–0.032 for each genotype vs *yw*; Fig. 2A; Table T1A). The four 12x genotypes did not differ from one another (ANOVA, p = 0.48). Because these genotypes carry only 5.6% (1/18th) of the RD histone genes present in *yw*, this reduced output nonetheless reflects an increase in per-gene transcription of 4.4-fold (range 4.0- to 4.9-fold across the four genotypes; mean 4.4 ± 0.7, SD across the 12 libraries), relative to the output expected from copy number alone (Fig. 2A).

**Figure 2.**
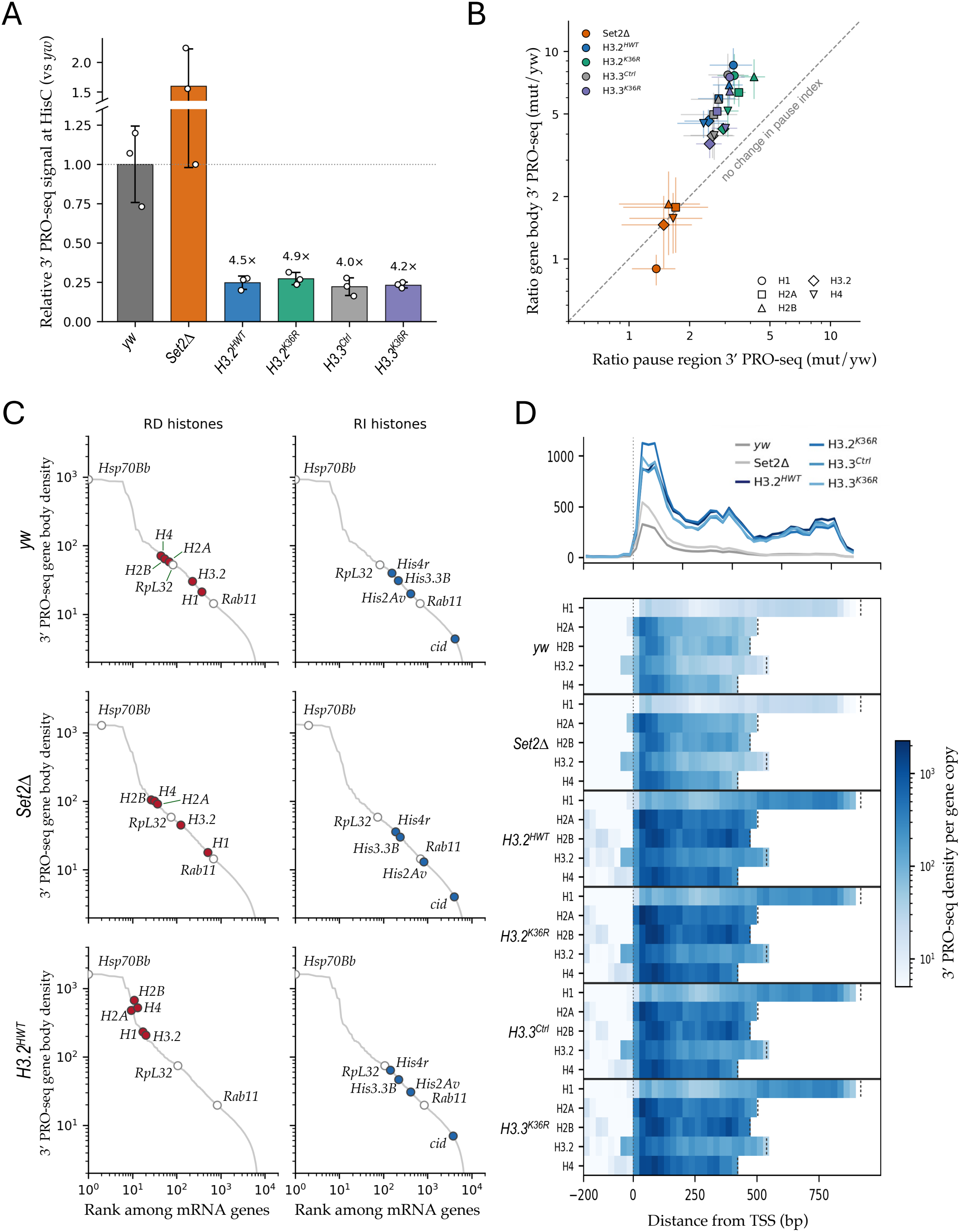
Reduced copy number is compensated by increased per-copy transcription. (A) RD histone array output (normalized 3′ PRO-seq signal over the RD genes) relative to *yw*, for each replicate library. The dashed line marks the output expected from copy number alone (1/18). The y-axis is broken at 1.35. (B) Per-copy pause-proximal (0 to +100 nt) and gene-body (+100 nt to the processing site) density relative to *yw*, for each subtype and genotype. The diagonal marks equal change in both windows. Error bars, SD (n = 3). (C) Rank of per-copy gene-body density for the five RD subtypes among ∼8,700 expressed mRNA genes in *yw*, *Set2*Δ and *H3.2^HWT^*. (D) Heat map of per-copy 3′ PRO-seq density along each RD subtype, from the TSS to the processing site, in each genotype.

By contrast, *Set2*Δ, which retains the full endogenous complement of RD histone genes, showed a trend toward higher array output relative to *yw* (1.6-fold; p = 0.23, n = 3), despite its unchanged copy number (Fig. 2A). No such trend was observed in the K36R-substituted genotypes examined here (e.g., comparing *H3.2^K36R^* to *H3.2^HWT^*), indicating that transcription of the RD array is not measurably affected by incorporation of K36R histones into chromatin (see Discussion).

The observed increase in nascent transcription could reflect greater initiation, greater elongation, or both. To distinguish between these possibilities, we measured pause-proximal and gene-body PRO-seq density separately in each genotype (Fig. 2B). We defined the pause-proximal window as 0 to 100 nt downstream of the corrected TSS, which captures both the pause peak and the post-pause plateau (Fig. 1C), and treated signal from +100 nt to the 3′ processing site as gene-body output. In all four 12x genotypes, both pause-proximal and gene-body density increased per copy relative to *yw*, but gene-body density increased to a greater degree (pause: 2.3- to 4.2-fold; body: 3.6- to 8.6-fold across the four 12x genotypes and five subtypes; Fig. 2B). Averaged over the five subtypes, the ratio of body to pause density rose 1.8- to 2.2-fold relative to *yw* (p < 0.05 for each genotype). This asymmetry suggests that copy number compensation acts disproportionately at the release of paused polymerase into productive elongation. The resulting gene-body density placed individual RD histone genes among the most highly transcribed loci in the genome. Ranked by per-copy gene-body density (measured from +250 nt, as for other mRNA genes; see Methods), the five RD histone subtypes placed between 9th and 22nd of ∼8,700 expressed mRNA genes in the 12x genotypes, compared with 37th (H2B), 38th (H4), 65th (H2A), 216th (H3.2) and 372nd (H1) in *yw* (Fig. 2C). The increase in per-copy density extended along the full length of every subtype (Fig. 2D).

*Set2*Δ showed a qualitatively different pattern. Pause-proximal and gene-body density increased by similar amounts (1.55-fold and 1.51-fold, respectively; body/pause ratio 0.96, p = 0.79), placing *Set2*Δ close to the diagonal expected if pause release were unchanged (Fig. 2B). This finding contrasts with the 12x genotypes, all of which fell well above this diagonal. Whatever underlies the trend toward higher array output in *Set2*Δ, it does not involve the shift toward pause release we identified upon copy number stress.

### Copy number compensation is incomplete, and unevenly distributed across histone subtypes

The preceding analyses treated the replication-dependent array as a single unit. To ask whether all five histone subtypes are compensated equally, we first examined their relative contributions to array output in *yw* (Fig. 3A). By density, H4 accounted for 32% of RD histone output, H2B for 28%, H2A for 21%, H3 for 13% and H1 for 6% (Table T1C). Density reflects the amount of polymerase per unit length rather than the total number of engaged polymerases, and the two quantities diverge when genes differ in length. Assuming similar elongation rates, density is proportional to the rate at which each gene produces transcripts and is therefore the measure relevant to stoichiometry. The gene-body windows analyzed here span a 2.5-fold range, from 323 nt for H4 to 372, 404 and 439 nt for H2B, H2A and H3.2, and 819 nt for H1. Weighting density by window length, a measure of engaged polymerase, doubled the H1 share to 12% (Fig. 3A).

**Figure 3.**
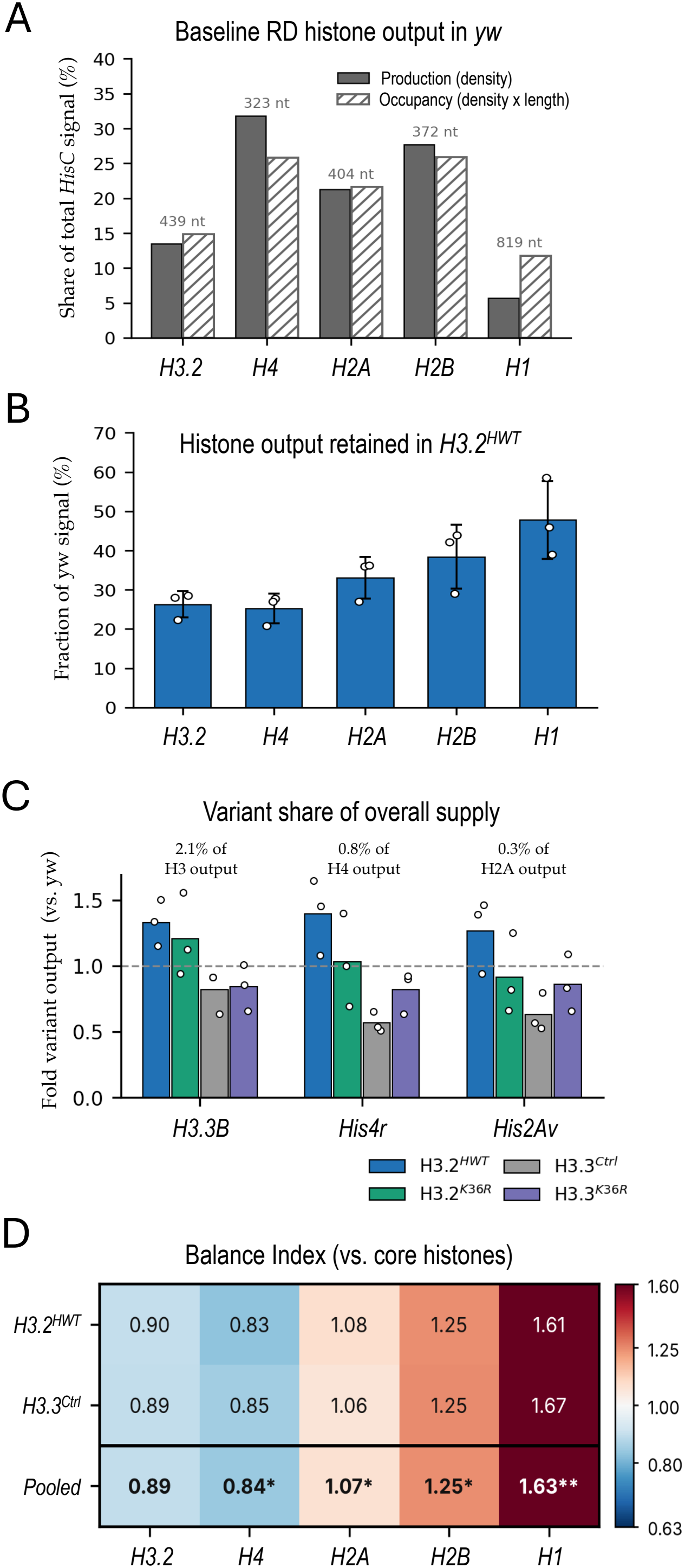
Compensation is unevenly distributed across histone subtypes. (A) Share of RD histone output contributed by each subtype in *yw*, calculated from gene-body density (left) or from density weighted by window length (right). (B) Output of each subtype in *H3.2^HWT^* as a percentage of that in *yw*. (C) Contribution of RI variant genes to total subtype output (left) and fold change in variant output relative to *yw* (right). (D) Balance Index for each subtype in the six genotypes: subtype output normalized to the geometric mean of the four core histone subtypes, relative to *yw*. *\*p < 0.05; **p < 0.01* (Welch’s t-test, pooled 12-copy controls vs *yw*).

We then measured nascent output separately for each subtype in *yw* and in *H3.2^HWT^* (Fig. 3B). Output fell in every subtype, but not by the same amount. H4 and H3 retained 25% and 26% of their *yw* output, respectively, whereas H2B and H1 retained 38% and 48%. H2A was intermediate at 33%. Because each value is a ratio within a single subtype, it does not depend on window length. Under copy number stress, therefore, the subtypes that supply the core of the nucleosome are not maintained in proportion to one another.

### The replication-independent variants do not offset the shortfall

Three of the five replication-dependent subtypes have a replication-independent counterpart: *H3.2* is partnered by *His3.3A* and *His3.3B*, *H4* by *His4r*, and *H2A* by *His2Av*. *H2B* and *H1* have none, because no H2B variant exists in *Drosophila* and *BigH1* is not expressed in third instar larvae.

We therefore asked whether variant transcription rises to meet the deficit in the three subtypes where a variant is available (Fig. 3C). In *H3.2^HWT^*, the variants supplied only a small share of total subtype output: 3.1% for H3 (*His3.3A* and *His3.3B* combined; 2.1% for *His3.3B* alone), 0.8% for H4 and 0.3% for H2A. Nor did variant output rise when RD copy number was reduced. No variant gene increased significantly relative to *yw* in any of the four 12x genotypes (fold change 0.57–1.39; Table T1E). Because library size factors were derived from the median mRNA gene (see Methods), these values also report variant output relative to that of a typical gene. Variant transcription thus tracked the transcriptome as a whole rather than the demand of its partner subtype, and trended lower in the two genotypes lacking *His3.3A* (*H3.3^Ctrl^* and *H3.3^K36R^*).

### Copy number reduction distorts the balance among histone subtypes

Because the five histone subtypes differed in the degree to which their *yw* output was retained under copy number stress (Fig. 3B), their relative proportions might also change, producing an imbalance in the stoichiometry required for nucleosome assembly. To quantify this predicted imbalance, we defined a Balance Index. For each library, the output of each subtype (its RD genes plus its RI variant genes; Fig. 3B) was divided by the geometric mean output of the four core histone subtypes in the same library, and this ratio was then divided by its geometric mean across the *yw* libraries (Fig. 3D; see Methods).

Both 12x control genotypes gave the same result. Balance Index values for H4 and H3 fell below parity (0.83–0.85 and 0.89–0.90, respectively), whereas H2B and H1 rose above it (1.25 and 1.61–1.67). H2A sat slightly above unity (1.06–1.08). Values for each library are given in Table T1C, and pooled comparisons in Table T1D. With the two controls pooled (Welch’s t-test, 6 vs 3 libraries), these shifts were significant for H4 (p = 0.017), H2A (p = 0.049), H2B (p = 0.026) and H1 (p = 0.003), but not for H3 (p = 0.29). Because the index is a ratio of ratios computed within each genotype, it is insensitive to library normalization, to the scaling used to convert between analyzed and actual gene copies, and to the unknown fraction of array copies that are transcriptionally engaged. H4 thus fell firmly below parity, and H3.2 trended in the same direction without reaching significance. Both subtypes have a replication-independent counterpart, whereas the two that rose furthest above parity, H2B and H1, do not.

### H3.3 and His4r become essential as replication-dependent copy number falls

To test whether replication-independent H3.3 becomes more essential as replication-dependent copy number falls, we measured adult eclosion across a dose series of *His3.3A* and *His3.3B* deletions (Fig. 4A). Adult eclosion was unaffected by replication-dependent copy number alone: animals carrying 216, 24 or 12 (diploid) copies eclosed at 90%, 85% and 82%, respectively. Deletion of *His3.3A* was likewise well tolerated, giving 82% eclosion at 216 copies and 73% at 12 copies. Removing both H3.3 genes produced a different result.

**Figure 4.**
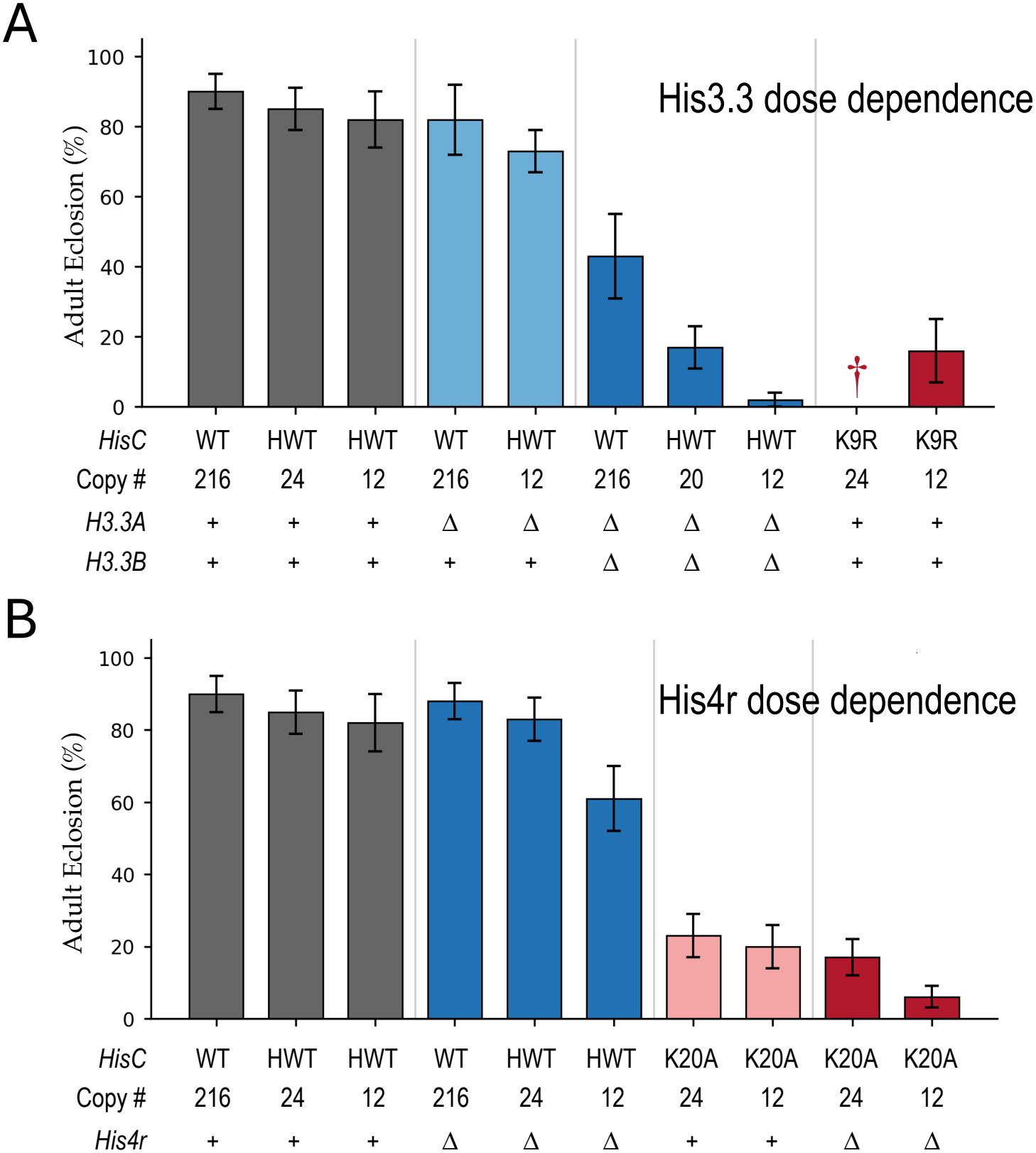
RI histone genes become essential as RD copy number falls. (A) Eclosion frequency of animals carrying 216, 24, 20 or 12 RD histone gene copies, with or without deletion of *His3.3A* or of both *His3.3A* and *His3.3B*, and of animals carrying *H3.2^K9R^* arrays. †, 20% pupation; no adults eclosed. (B) Eclosion frequency of *His4r* mutants and controls at 216, 24 and 12 copies, on a wild-type or *H4K20A* background. Viability data were either performed for this study or extracted from Crain et al. (2022), Salzler et al. (2023) and McPherson et al. (2023); see supplementary data.

*His3.3AB*Δ animals eclosed at 43% when analyzed on the endogenous 216x background; this fraction fell to 17% at 20x and only 2% at 12x (REFS -data sources in fig legend). The same genetic lesion therefore carries a twenty-fold difference in viability cost depending on the number of replication-dependent histone genes.

A similar dose dependence was observed upon loss of *His4r*, albeit with a smaller amplitude (Fig. 4B). On an otherwise wild-type background, *His4r* mutants eclosed at 88% against 90% for controls. At 24x, the two were again indistinguishable (83% vs 85%). Only at 12x did a viability cost appear, with eclosion falling to 61% against 82% for control siblings.

Crossing the same alleles into an *H4^K20A^* background, where baseline eclosion is already reduced, gave 17% against 23% at 24x and 6% against 20% at 12x (Refs for data).

A substitution that is poorly tolerated on its own showed the opposite relationship (Fig. 4A). *H3.2^K9R^* animals eclosed at 16% with 12 transgenic copies but produced no adults at 24x, with only 20% of these animals arresting as pupae (the rest died as larvae). Together these data demonstrate that the viability cost of losing an RI histone gene scales with the severity of its corresponding RD subtype deficit. Moreover, this scaling is specific to variant loss rather than a general feature of histone gene perturbation.

### Polymerase accumulates at a fixed position downstream of the histone 3′ processing site

In metazoa, the RD histone transcripts are not polyadenylated. They terminate at a conserved stem-loop that directs assembly of the U7 snRNP histone cleavage complex (Dominski and Marzluff, 2007; Marzluff et al., 2008). Cleavage occurs after a CA dinucleotide about five nucleotides downstream of the stem-loop, upstream of a purine-rich histone downstream element (HDE) that base-pairs with U7 snRNA (Mowry and Steitz, 1987; Scharl and Steitz, 1994; Dominski et al., 2005). The ends of these genes are poorly defined in the dm6 reference build. The annotated 3′ ends of *His1*, *His2A*, *His3* and *His4* lie 8 to 74 nt upstream of the true processing site, whereas those of *His2B* lie 123 nt downstream, extending well past the stem-loop to a cryptic polyadenylation site. Dominant TSS calls from our PRO-seq analysis are also displaced, falling 3 to 14 nt downstream of the true start site for *His1*, *His2A* and *His3*, and within the coding sequence for most *His2B* and *His4* genes. We therefore redefined both ends of each RD gene in dm6, locating the processing site from genomic sequence and placing the TSS using Start-seq mapping data (see Methods), and re-anchored all analyses accordingly. The corrected coordinates for all 102 gene copies are provided in Table T2.

Aligned on the processing site, 3′ PRO-seq signal in all three control genotypes showed a reproducible peak 20 to 30 nt downstream of the 3′ cleavage site (Fig. 5A). The position of this peak did not shift between genotypes, and the shape of the distribution across the processing site was essentially superimposable once each genotype was normalized to its own maximum. Only the amplitude differed. To examine this accumulation in sequence context, we pooled the five subtypes and aligned the profile with their consensus sequence (Fig. 5B). Upstream of the cleavage site, the stem-loop is conserved in exact register across all five subtypes, confirming that the anchors are correctly placed. Downstream, the sequences diverge except for a run of four T residues at approximately +23 to +27, shared by all five and lying directly beneath the maximum density peak. Polymerase therefore accumulates at a defined distance past the cleavage site in wild-type animals, and copy number reduction increases the amount of polymerase in that window without changing its location.

**Figure 5.**
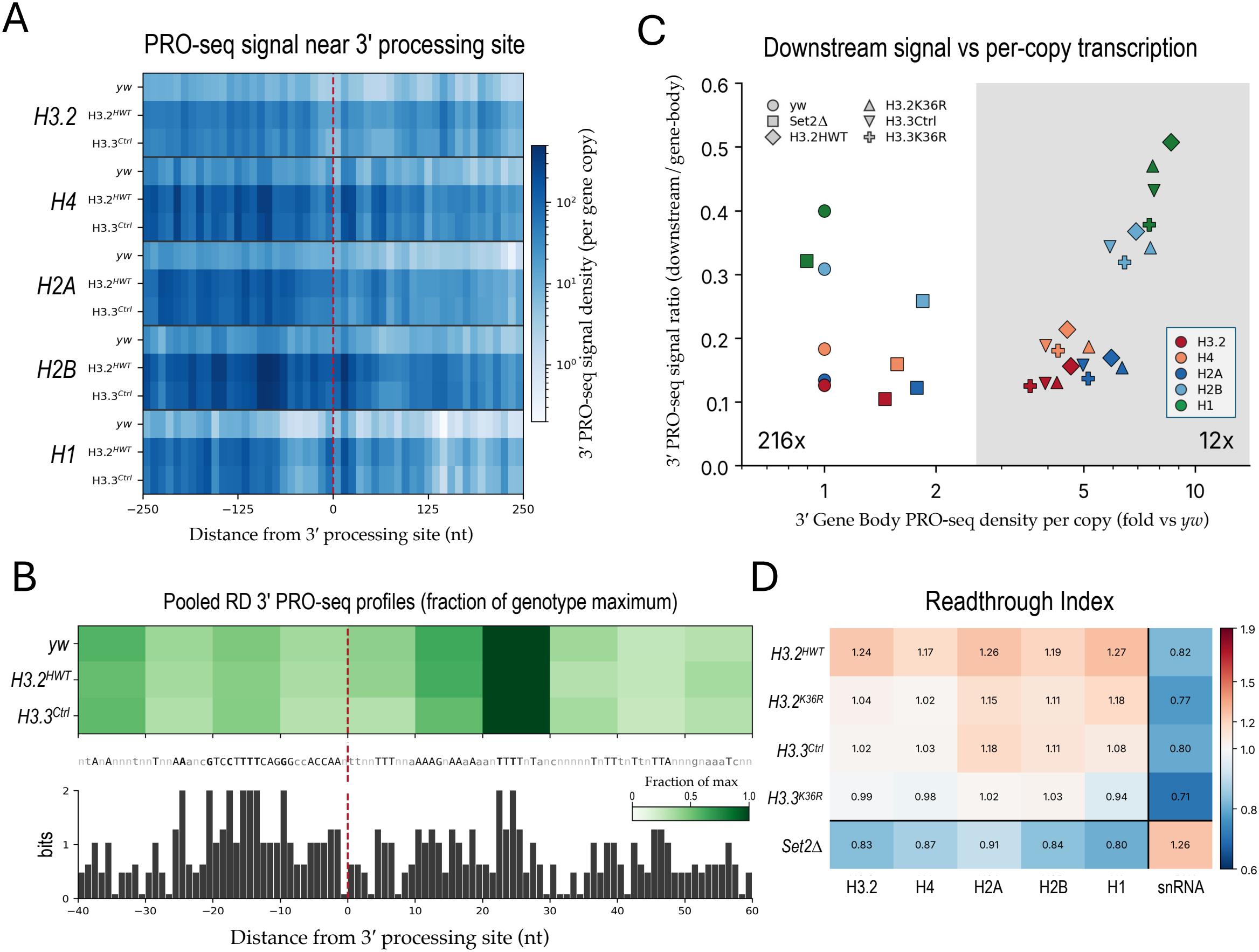
Polymerase arrests at a fixed position downstream of the histone processing site. (A) Heat map of per-copy 3′ PRO-seq density from −250 to +250 nt around the processing site for each RD subtype in *yw*, *H3.2^HWT^* and *H3.3^Ctrl^*. The dashed line marks the cleavage site. (B) Pooled RD 3′ PRO-seq profiles in 10 nt bins, scaled to the maximum of each genotype (top), aligned with the consensus sequence and information content of all RD gene copies (bottom). The bracket marks the arrest site mapped downstream of *Drosophila* H3, H4 and H2B processing sites in vitro (Adamson and Price, 2003). (C) Ratio of downstream to gene-body signal plotted against per-copy gene-body density relative to *yw*, for each subtype and genotype. Shading marks the 12-copy genotypes. (D) Readthrough Index (downstream to gene-body ratio relative to *yw*) for each RD subtype and for Pol II-transcribed snRNA genes (n = 21).

### Downstream signal tracks transcription through the gene body

To relate signal beyond the processing site to transcription through the gene, we computed the ratio of downstream to gene-body signal for each subtype. Downstream signal was the mean density from the cleavage site to the adjacent gene: to the processing site of the convergent partner for H4 and H2A (344 nt) and for H2B and H1 (247 nt), and to the H1 TSS for H3.2 (1,320 nt). Gene-body signal was the mean density from +100 nt to the processing site, a window that excludes the promoter-proximal pause (see Methods).

Excluding the pause is important here. Compensation raised gene-body density more than pause density (Fig. 2B), so a reference window that included the pause would rise less than gene-body density and inflate the ratio at 12 copies. Plotted against per-copy gene-body density relative to *yw*, the 216x and 12x genotypes separated completely along the x-axis, but the ratio itself changed little (Fig. 5C). Within subtypes, the ratio rose modestly with per-copy transcription (Spearman’s ρ = 0.49–0.89 across six genotype means), significantly for H1 (ρ = 0.89, p = 0.02) and H3.2 (ρ = 0.83, p = 0.04). Because the six genotypes fall into two copy-number groups, these correlations largely reflect the contrast between them rather than a graded relationship. Between subtypes, baseline ratios differed by more than three-fold: H1 and H2B had the highest ratios, and H2A and H3.2 the lowest. Each subtype therefore has its own characteristic level of downstream signal, which changed little under copy number stress.

### Readthrough changes little under copy number stress

To compare genotypes directly, we defined a Readthrough Index as the ratio of downstream to gene-body signal in each genotype relative to its value in yw for the same subtype (see Methods). Both terms are measured within the same gene and library, so the index is unitless and independent of library normalization or gene copy number. Averaged over the four 12x genotypes, the index was 1.15 for H2A, 1.12 for H1, 1.11 for H2B, 1.07 for H3.2 and 1.05 for H4 (Fig. 5D). None of these differences remained significant after correction for multiple testing. Only *H3.2^HWT^* showed a consistent increase across all five subtypes (1.17– 1.27), whereas *H3.3^K36R^* remained at 0.94–1.03. When the reference window was restricted to the last 250 nt of each gene body, the index fell to 0.84–0.96 for every subtype (Table T3A). Thus, 12x genes carry slightly more polymerase toward their 3′ ends, but no excess beyond the processing site.

The Pol II-transcribed snRNA genes share the layout of the RD histone genes: short transcription units that produce non-polyadenylated RNAs whose 3′ ends are formed cotranscriptionally. They showed no increase in any 12x genotype (0.71–0.82; Fig. 5D). *Set2*Δ animals, which carry the full endogenous array, had slightly lower index values than yw at all five RD subtypes (0.80–0.91), whereas their snRNA index was higher (1.26). Copy number reduction therefore raised per-copy gene-body density 3.6- to 8.6-fold (Fig. 2B) with little or no change in the fraction of polymerase found beyond the processing site.

## Discussion

### Copy number compensation acts through the cell-cycle switch

Reducing RD histone gene copy number eighteen-fold lowered nascent output from the array to about a quarter of that in wild-type (Fig. 2A). Each remaining copy was therefore transcribed about 4.4 times as actively as the average copy in the endogenous cluster. Most of this increase came from release of paused polymerase into productive elongation, rather than from greater initiation (Fig. 2B). Pause position was unchanged, whereas post-pause signal roughly doubled (Fig. 1D), so the array increased throughput without remodeling the architecture of initiation.

Release from the promoter-proximal pause is also the step through which RD histone genes are coupled to the cell cycle (Kemp et al., 2025). In *Drosophila*, polymerase accumulates in the HLB outside S phase, and Cyclin E•Cdk2-dependent phosphorylation of Mxc releases it into active elongation at the G1–S transition (Kemp et al., 2025). Mxc is the fly orthologue of NPAT (Rajendra et al., 2010; White et al., 2011), which is phosphorylated by Cyclin E•CDK2 at the histone locus of mammalian cells and stimulates histone gene transcription as cells enter S phase (Ma et al., 2000; Zhao et al., 2000). In human cells, Cyclin E•CDK2 activity and feedback from soluble histone protein together shape the burst of histone synthesis in S phase (Armstrong et al., 2023), suggesting that this mode of control is conserved. Copy number compensation therefore acts on the same step that normally controls histone gene output in each cell cycle. The histone array thus appears to amplify an existing switch, rather than invoking a separate mechanism.

Amplifying this switch nonetheless fell well short of the eighteen-fold increase needed to restore wild-type output. At 12 copies, each RD histone subtype ranked among the 25 most highly transcribed genes in the wing disc (Fig. 2C), so the transgenic copies approach the highest per-copy output of all mRNA genes observed in this tissue. The shortfall may therefore reflect a limit on how much polymerase a single histone gene can carry, rather than a failure to sense the deficit. Assembly of the HLB itself does not appear to be limiting, as the HLB is close to normal size in wing disc cells of 12-copy animals (Hur et al., 2020). Steady-state levels of histone mRNA, by contrast, are close to normal in these animals (McKay et al., 2015), so most of the difference between nascent output and steady-state abundance must be made up after transcription, most likely by changes in mRNA stability or turnover.

Ahmad et al. (2026) profiled RNA polymerase II by CUT&Tag in wing discs of animals homozygous for the *H3.2^HWT^* transgenic array (24 copies per genome). Per copy, Ser5-phosphorylated polymerase rose sharply and Ser2-phosphorylated polymerase rose more modestly, whereas Mxc and Mute occupancy scaled with copy number and H3K9me1 and H3K9me2 declined. Of these chromatin changes, the decline in H3K9 methylation is the most informative. Both marks are abundant at the wild-type locus, so a large per-copy decrease requires the loss of a real signal, whereas apparent per-copy gains in marks that are nearly absent from the locus, such as H3K9me3, H3K27me3 and H3K36me3, reflect small changes in low counts (Ahmad et al., 2026). Loss of H3K9me1 and H3K9me2 as copy number falls suggests that silencing of histone repeats relies on a facultative, reversible form of H3K9 methylation that is relieved when the remaining copies are needed. Loss of Su(var)3-9 alone did not derepress histone gene reporters (Ahmad et al., 2026), so this activity may involve another or a redundant methyltransferase. These results fit a long-standing view that only a subset of the roughly 200 repeats at the endogenous locus is transcribed at any time, the remainder being silenced (Ner et al., 2002; Ito et al., 2012).

Because PRO-seq reports the average across all copies, our data cannot distinguish faster transcription of already active copies from recruitment of copies that are silent in wild-type animals. Part of the 4.4-fold per-copy increase in *H3.2^HWT^* may therefore reflect activation of repeats that are silent at the endogenous locus.

In this context, CUT&Tag measures where polymerase is bound, not how much RNA it transcribes. Further, Ser5 and Ser2 phosphorylation are imperfect markers of paused and elongating polymerase. Measuring nascent transcription addresses both points. Per-copy output rose 4.4-fold, and the ratio of gene-body to pause-region signal roughly doubled (Fig. 2B). Because silent histone repeats contribute neither pause-region nor gene-body signal, this ratio does not depend on the fraction of copies that are active. The shift from paused to elongating polymerase therefore reflects a change in how each transcribed copy behaves, not only in how many copies are transcribed.

*Set2*Δ animals, which retain the endogenous *HisC* array, showed a non-significant trend toward higher output without any change in the ratio of gene-body to pause-region signal (Fig. 2A, B). Moreover, K36R substitution did not alter output from the 12x array (Fig. 2A). Thus, whatever effect *Set2* loss has on the *HisC* locus differs from the response to overall histone copy number reduction.

### A shared repeat unit does not ensure a shared response

Pause release explains how output rises at reduced copy number, but not how the increase is divided among the five subtypes. The five RD histone genes share a single repeat unit, and the two core pairs are transcribed from bidirectional promoters. Tandem organization has been proposed to ensure that equal amounts of each histone mRNA are produced (Marzluff et al., 2008), and one might therefore expect the array to adjust all five genes in unison. It did not. H4 and H3 retained 25% and 26% of their wild-type output, H2A 33%, and H2B and H1 38% and 48% (Fig. 3B). As a result, the Balance Index fell below parity for H3 and H4, but rose above it for H2B and H1 (Fig. 3D). The two divergent gene pairs thus behaved as separate units: the H3 and H4 genes fell short, whereas the H2A and H2B genes ran in surplus. Thus, sharing a repeat unit does not ensure a uniform transcriptional response; whether stoichiometry is restored post-transcriptionally remains to be tested.

A recent study offers a possible basis for this difference. Mute, an HLB component that binds the histone locus, is required for maximal expression of H1, H2A and H2B but not for expression of H3 and H4 (Geisler et al., 2026). The histone genes therefore differ in their dependence on at least one HLB factor, and subtype-specific regulation of this kind could allow the two pairs to respond differently when per-copy demand rises.

A second explanation, not exclusive of the first, concerns H4 itself. Soluble histone H4 is thought to localize to the HLB and repress histone gene transcription (Ahmad et al., 2026). If free H4 is what represses the array, such a feedback loop would respond only to H4 levels, holding H4 near the threshold that relieves repression while the other subtypes follow whatever activity that allows. Subtypes with a greater capacity to respond, such as the Mute-dependent H2A, H2B and H1 genes, would then run in surplus, whereas H4 would remain close to, but slightly below, demand. Feedback of this kind could explain why H4 remained the most deficient subtype under copy number stress (Fig. 3D).

The RI histone variants, which lie outside the array, did not respond to the RD deficit at the level of transcription. No variant gene increased significantly in any 12-copy genotype, and variant output tracked that of the transcriptome as a whole (Fig. 3C; Table T1E). In this respect, compensation at the histone locus resembles that at the snRNA arrays, where altering the dose of one gene family does not change transcription of another (Mangin et al., 1985).

Genetically, however, the variants became more important as RD copy number fell. Animals tolerate 12 copies well, eclosing at 82% compared with 90% for animals with the endogenous array (Fig. 4A). Loss of both H3.3 genes, by contrast, reduced eclosion to 43% at 216 copies, 17% at 20 copies and 2% at 12 copies (Fig. 4A), and loss of *His4r* had little cost until RD copy number fell to 12 (Fig. 4B). Conversion of both *H3.*3 genes to H3.2 protein sequence restores eclosion of 12-copy animals to roughly a third of the expected number (McPherson et al., 2027). Thus, the requirement for the *H3.3* genes at low RD copy number reflects, at least in large part, the H3 levels that they supply rather than a function unique to H3.3 protein. RI variants have also been implicated in RD histone pre-mRNA processing: depletion of H2Av or H3.3 impairs processing in cultured *Drosophila* cells, and loss of H2Av reduces recruitment of U7 snRNP to the HLB (Wagner et al., 2007). The rescue by H3.2 conversion argues that, for H3.3 at least, histone supply is the dominant contribution at low copy number. These two RI variants are partially redundant with the two RD subtypes that fall furthest below parity, H3 and H4 (Fig. 3D). A small, constitutive contribution from the RI genes thus becomes essential when the RD supply of the same subtype falls short.

*H3.2^K9R^* shows the opposite relationship: it is more deleterious at 24 copies than at 12 (Fig. 4A), as expected if its cost scales with the amount of mutant histone produced. The increasing cost of variant loss at low copy number therefore reflects histone supply, not a general sensitivity of 12-copy animals to histone gene perturbation.

### A robust arrest site at the histone 3′ end

With four to eight times more polymerase moving through each gene body, more polymerase also reaches the 3′ end, where it must be released and its transcripts correctly processed. RNA polymerase accumulated 20 to 30 nt downstream of the cleavage site at all five RD histone genes, and the position of this peak did not change with copy number (Fig. 5A, B). Sequence conservation downstream of the processing site was limited to a run of T residues at about +23 to +27; the region just beyond it was not conserved among the array copies (Fig. 5B). Adamson and Price (2003) mapped an arrest site 32 to 35 nt downstream of the processing site of *Drosophila* H3, H4 and H2B genes in vitro. Arrest occurred in purified elongation complexes without added factors, and the authors noted a T-rich element downstream of the HDE. Arrest at a run of T residues is consistent with destabilization of the RNA:DNA hybrid by weak rU:dA pairs, as at intrinsic arrest sites characterized for purified Pol II (Reines et al., 1989; Kerppola and Kane, 1990; reviewed in Estell and West, 2025). Such a mechanism specifies the region of arrest but not the exact nucleotide at which polymerase stops. Our in vivo peak and the in vitro arrest site both lie immediately downstream of the conserved T-run, and we conclude that they reflect the same event.

Because arrest is set by sequence, its position should not depend on copy number, as we observed.

Copy number reduction increased the amount of polymerase in the downstream region, but largely in proportion to transcription through the gene body (Fig. 5C, D). Although each 12-copy gene was transcribed four to eight times more actively than a gene in the endogenous array, the fraction of polymerase found beyond the arrest site changed little. This was not a foregone conclusion. Arrested complexes can be chased into longer transcripts in vitro (Adamson and Price, 2003), and in yeast, a sequence-dependent arrest site that blocks Pol II under low transcription is bypassed under high transcriptional activation (Kulish and Struhl, 2001). The histone arrest site, by contrast, retained its efficiency across a wide range of polymerase density. This robustness is consistent with correct processing of histone mRNAs at steady state in 12-copy animals (McKay et al., 2015).

Which factors convert arrest into termination at histone genes remains unclear. One candidate is Restrictor, a complex of ZC3H4, known in *Drosophila* as Suppressor of sable [Su(s)], and WDR82, which binds Ser5-phosphorylated Pol II (Austenaa et al., 2015; Brewer-Jensen et al., 2016; Estell et al., 2023). Restrictor has no catalytic activity. Rather than terminating polymerase itself, this complex slows early elongation and thereby renders polymerase susceptible to termination by other machineries, including the cleavage and polyadenylation specificity factor (CPSF) and Integrator complexes (Mimoso et al., 2025). Integrator acts mainly at the promoter-proximal pause, whereas Restrictor acts over a downstream "restriction zone" of several kilobases, and U1 snRNP bound at a 5′ splice site counteracts both (Estell et al., 2025; Mimoso et al., 2025). Most mRNAs therefore escape Restrictor (Fridell and Searles, 1994). RD histone genes lack introns and lie entirely within this zone, and ZC3H4 shows its highest genomic occupancy at histone and snRNA loci in human cells (reviewed in Estell and West, 2025). A third Restrictor component, ARS2, binds the histone processing factor FLASH (Kiriyama et al., 2009; Estell et al., 2023). Restrictor could therefore slow polymerase as it approaches the processing site, favoring capture at the T-rich arrest site and handoff to the U7 snRNP-dependent cleavage complex, whose CPSF73 endonuclease is shared with the polyadenylation machinery (Dominski et al., 2005; Kolev and Steitz, 2005). Because loss of ZC3H4 does not detectably disrupt histone gene transcription in human cells (Estell and West, 2025), any such role is likely to be redundant with intrinsic arrest.

### Why so many histone genes?

From pause release to 3′ end formation, the response to copy number reduction in somatic cells is robust: with per-copy transcription raised 4.4-fold and steady-state mRNA close to normal, 12 copies support normal development (McKay et al., 2015; this study). Why, then, does *D. melanogaster* maintain ∼100 copies per haploid genome (McKay et al., 2015; Bongartz and Schloissnig, 2019)? The answer probably lies in the germline. Marzluff et al. (2008) suggested that the large number of histone genes in *D. melanogaster* may be needed towards the end of oogenesis, when nurse cells synthesize histone mRNAs destined for the egg within a brief window after their final endocycle (Ruddell and Jacobs-Lorena, 1985; Walker and Bownes, 1998). Consistent with this idea, SLBP and U7 snRNA are both required for oogenesis (Lanzotti et al., 2002; Godfrey et al., 2006), and animals with 12 copies often display severe defects in egg chamber development, lose germline stem cells in the testis and show reduced fertility, whereas those with 20+ copies display wild-type fertility (Zhang et al., 2019). During oogenesis, nurse cells provision the oocyte with enough histone mRNA and protein to carry the embryo through 13 rapid syncytial divisions, and zygotic histone production becomes essential only after the midblastula transition (Günesdogan et al., 2014). Thus, demand for histone output in the ovary far exceeds that of a dividing somatic cell, even allowing for the high ploidy of nurse cells, which multiplies whatever number of copies the array provides. Our data suggest why copy number, rather than per-copy output, would limit this supply. Individual histone genes in 12-copy animals already approach the highest per-copy output of genes in the wing disc. If a similar ceiling applies in the germline, histone output there can rise only by harnessing more copies, and so array size would be set by the demands of egg production rather than by somatic growth.

This view also accounts for how the array can vary. Histone gene number and organization differ widely among animals (Falcone et al., 2026), and copy number varies even within *D. melanogaster*, whose populations carry between about 30 and 150 copies of the histone array (reviewed in Falcone et al., 2026), consistent with unequal exchange between repeat units (Shukla et al., 2025). Because somatic tissues tolerate large changes in copy number, such variation would be exposed to selection mainly through its effects on fecundity. The large histone array of *D. melanogaster* may therefore be maintained by selection for maternal histone supply to the egg. Copy number compensation in somatic cells would then allow array size to drift without cost to somatic development.

## Materials and methods

### Fly stocks and genetics

Flies were raised on standard cornmeal–molasses medium at 25°C. The six genotypes used for PRO-seq have been described in detail (Sultana et al., 2026). Briefly, *Set2*Δ animals carry the *Set2^1^* null allele and are compared with *yw* controls (Larschan et al., 2007; Salzler et al., 2024). *H3.2^HWT^* and *H3.2^K36R^* animals carry a 12-copy array of the 5-kb RD histone repeat unit, wild type or encoding H3.2 K36R, integrated at the VK33 attP site and hemizygous over a deletion of the endogenous histone locus, *Df(2L)HisC^ED1429^* (Δ*HisC*) (McKay et al., 2015; Meers et al., 2017, 2018; Salzler et al., 2023). *H3.3^K36R^* animals carry a CRISPR-generated *His3.3B^K36R^* allele as the sole source of H3.3 on a *His3.3A* null background (Sakai et al., 2009), and *H3.3^Ctrl^* animals carry wild-type *His3.3B* on the same background (Salzler et al., 2023). Crossing schemes and complete genotypes are given in McKay et al. (2015) and Salzler et al. (2023, 2024). [Sources and genotypes for the *His3.3AB*Δ, *His4r*, H4K20A, 24-copy and *H3.2^K9R^* animals in Fig. 4.]

### Viability assays

Larvae of the desired genotype were identified by the absence of GFP-marked balancer chromosomes and transferred to fresh vials (50 larvae per vial). Eclosion frequency was calculated as the number of adults that emerged divided by the number of larvae transferred, and each vial was treated as a biological replicate.

### PRO-seq

The PRO-seq data analyzed here are described in Sultana et al. (2026), where details of nuclei isolation, library construction and primary processing are given in full and GEO accession numbers provided. Briefly, nuclei were isolated from wing imaginal discs of wandering third-instar larvae (about 100 discs per biological replicate, three replicates per genotype), permeabilized and cryopreserved. Run-on reactions were performed on 500,000 nuclei per sample with human cells added as a spike-in, and libraries were prepared as described (Mahat et al., 2016; Mimoso and Goldman, 2023) and sequenced on the Illumina NovaSeq platform. After UMI extraction (Smith et al., 2017) and adapter trimming (Martin, 2011), paired-end reads were aligned to a combined dm6 and hg38 index with bowtie2 (Langmead and Salzberg, 2012), deduplicated, and converted to strand-specific files of RNA 3′ ends (marking the position of the polymerase active site) and 5′ ends at single-nucleotide resolution. As in Sultana et al. (2026), multi-mapping reads were retained; with bowtie2 defaults, each such read is assigned at random to one of its equally good genomic locations. Because the RD histone repeat units are nearly identical, signal from individual copies is therefore not informative on its own. For all analyses of RD histone genes, we summed signal across every copy of a given subtype, which is equivalent to collapsing the array onto a single consensus repeat unit without remapping the reads.

### Gene annotation

Genes were annotated using FlyBase release 6.68. Dominant TSSs and transcription end sites of active genes were assigned with GGA, which combines RNA-seq and 5′ PRO-seq reads, as described (Sultana et al., 2026). For the 102 RD histone gene copies in the dm6 *HisC* assembly, both gene ends were redefined. Processing sites were located from genomic sequence in each copy: the stem-loop was identified, and the cleavage site was placed 5 nt downstream of the 3′ end of the stem, after the conserved CA dinucleotide. TSSs were placed using published Start-seq and TSS mapping data (Nechaev et al., 2010; Guglielmi et al., 2013). The resulting TSS-to-processing-site distances were 919 nt for H1, 504 nt for H2A, 539 nt for H3.2, 472 nt for H2B and 423 nt for H4 (Table T2). For analyses downstream of the processing site, we used the 89 copies that lie more than one repeat unit from an array boundary and do not flank an assembly gap larger than 2 kb, so that their downstream sequence represents a normal repeat-unit neighborhood; the full set of 102 copies gave equivalent results. Pol II-transcribed snRNA genes (n = 21) were used as controls; the Pol III-transcribed U6, U6atac and 7SK genes were excluded.

### Promoter classes

To provide a reference for the shape of the RD histone promoters (Fig. 1C; Fig. S1), the 8,437 mRNA genes with a dominant TSS were grouped into four classes by k-means clustering (k = 4) of their 3′ PRO-seq profiles in *yw* from −100 to +250 nt, each profile scaled to its own maximum [confirm input and scaling]. The classes were named by the position and spread of the pause peak: Early (n = 1,619), Canonical (n = 4,350), Late (n = 1,700) and Diffuse (n = 768). The classes are used here only as a descriptive reference.

### Signal matrices

Signal matrices were generated per replicate with deepTools computeMatrix (Ramírez et al., 2016) in reference-point mode using strand-separated bigWig files and 10 nt bins. Promoter matrices spanned −100 to +250 nt around the dominant or corrected TSS. Matrices for the 3′ end analyses spanned −1,000 to +2,000 nt around the processing site of each RD gene copy, or around the annotated 3′ end of snRNA genes. Gene-body matrices for mRNA genes spanned −500 to +2,500 nt around the dominant TSS in 25 nt bins, with bins downstream of the annotated 3′ end masked. Row identities were verified against the anchor files for every matrix used.

### Normalization

Libraries were normalized by median-of-ratios size factors computed on TSS-to-TES 3′ PRO-seq signal of expressed mRNA genes, excluding histone genes. These factors agreed within 1–5% with the DESeq2 size factors calculated independently by the sequencing core. Human spike-in recovery was 0.7–0.9% of reads in every genotype, with no difference between genotypes, and the spread of spike-in factors among replicates of a single genotype exceeded the differences between genotypes; spike-ins were therefore not used. Per-copy values were obtained by dividing normalized signal by the number of RD gene copies per diploid genome (216 for *yw* and *Set2*Δ, 12 for the replacement genotypes). Measures expressed as ratios within a single gene and library (the Balance Index and the Readthrough Index) do not depend on library normalization.

### Quantification of histone gene output

Array output (Fig. 2A) was calculated as the normalized 3′ PRO-seq signal over the RD histone genes, from the TSS to the processing site (Table T1A). For description, the RD share of total signal across a reference set of 10,242 loci is also given (Table T1B). Per-copy fold change was calculated as the ratio of array output in each replacement genotype to that in *yw*, multiplied by 18 (216/12). Pause-proximal signal was the mean density from 0 to +100 nt relative to the corrected TSS, and gene-body signal the mean density from +100 nt to the processing site (Fig. 2B). For comparison with other genes (Fig. 2C), per-copy gene-body density was measured from +250 nt to the 3′ end, as for mRNA genes, and ranked among the ∼8,700 expressed mRNA genes. Subtype shares (Fig. 3A) were calculated from gene-body density and from density weighted by window length. The dm6 HisC assembly contains 23 repeat units. Because multi-mapping reads are distributed among identical copies, subtype output was calculated as the mean gene-body density per analyzed copy multiplied by 23, plus the output of the corresponding RI variant genes (His3.3A and His3.3B for H3, His4r for H4, His2Av for H2A). Retained output (Fig. 3B) was the ratio of per-subtype output in *H3.2^HWT^* to that in *yw*. The Balance Index (Fig. 3D) was calculated by dividing the output of each subtype by the geometric mean output of the four core histone subtypes within the same library, and dividing this ratio by its geometric mean across the three *yw* libraries; that is, BI_s_ = (O_s_/G_core_)/(O_s_/G_core_)_yw_, where O_s_ is the output of subtype *s* and G_core_ the geometric mean output of H2A, H2B, H3 and H4 in the same library. RI variant output (Fig. 3C) was measured over the gene body of each variant gene and expressed as a share of total subtype output and as a fold change relative to *yw*.

### Analysis of the 3′ end

For the profiles in Figure 5A, signal around the processing site was averaged over gene copies of each subtype and genotype. For Figure 5B, the sequences of all gene copies were aligned on the cleavage site, and per-position information content was calculated from the alignment [tool]. Downstream signal was the mean density from the cleavage site to the adjacent gene: to the processing site of the convergent partner for H4 and H2A (344 nt) and for H2B and H1 (247 nt), and to the H1 TSS for H3.2 (1,320 nt).

Gene-body signal was the mean density from +100 nt to the processing site. This window excludes the promoter-proximal pause, whose share of signal falls at reduced copy number (Fig. 2B); a reference window that included the pause would therefore inflate the ratio at 12 copies. The Readthrough Index is the downstream to gene-body ratio for each genotype divided by the mean ratio in *yw* for the same subtype. As a robustness check, the last 250 nt of each gene body was also used as the reference (Table T3A). For snRNA genes, the reference window was −100 to 0 nt and the downstream window 0 to +250 nt relative to the annotated 3′ end.

### Statistics

Each replacement genotype was compared with *yw* using Welch’s t-test on replicate values (n = 3 per genotype). Where the four 12-copy genotypes were pooled (n = 12) or the two 12-copy control genotypes were pooled (n = 6), the pooled values were compared with *yw* by Welch’s t-test. Differences among the four 12-copy genotypes were tested by one-way ANOVA. Correlations were assessed by Spearman’s rank correlation. Where several subtypes were tested together, p values were adjusted by the Benjamini–Hochberg method. Analyses were performed in Python [versions of numpy, scipy, pandas].

## Acknowledgments

We thank K. Adelman, S. Goldman, and the Harvard Medical School Nascent Transcriptomics Core for PRO-seq library construction and data processing, B. Marzluff and B. Duronio for insights, discussions and comments, and the Bloomington Drosophila Stock Center (NIH P40OD018537) for fly stocks. This work was supported by the National Institutes of Health (NIGMS) grant R35-GM136435 to A.G.M.

---

**Figure S1.**
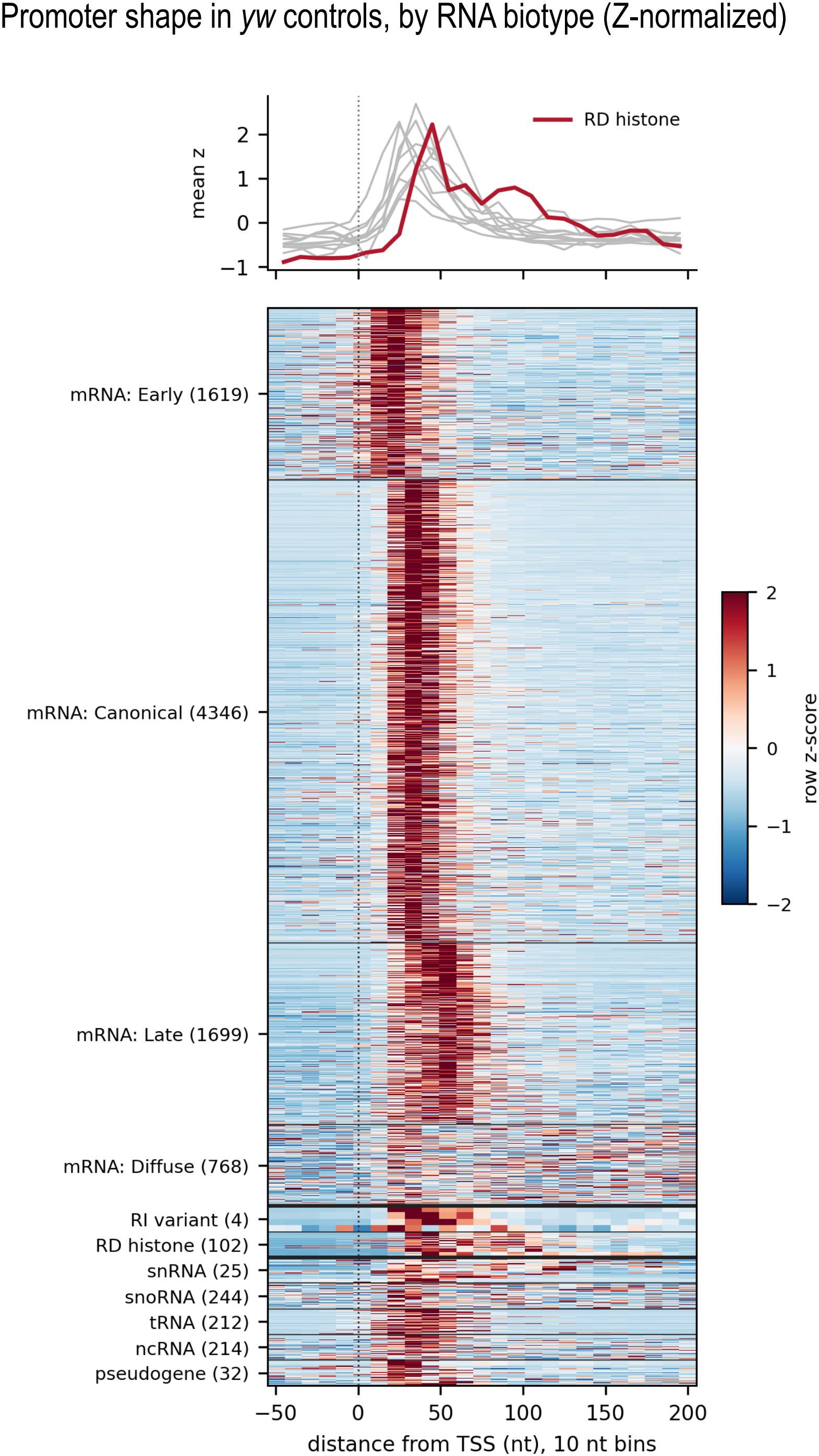
Promoter profiles of individual genes. Per-gene 3′ PRO-seq profiles in *yw* underlying the class averages in Figure 1C, shown as row-scaled z-scores and grouped by class.

